# Residue-contact consensus does not imply catalytic plausibility: a dependence-aware test of pose agreement in ensemble docking of Escherichia coli β-galactosidase

**DOI:** 10.64898/2026.12.22.776159

**Authors:** Ahmed Faris, Faraj Salem, Ali Abdulla, Rani Altoum

**Affiliations:** Qatar Science and Technology School (QSTSS), Doha, Qatar

**Author notes:** Corresponding author: Ahmed Faris, Qatar Science and Technology School (QSTSS).

**Keywords:** molecular docking, ensemble docking, pose validation, interaction fingerprints, consensus, β-galactosidase

## Abstract

Interaction fingerprints are used to compare and prioritize docking poses. Does recurrence of the same residue contacts across receptor structures establish catalytic plausibility? We tested this inference directly. Escherichia coli β-galactosidase (LacZ) is one of the few systems in which the geometric requirements for a productive pose follow from mechanism rather than from an experimental complex, because the catalytic nucleophile Glu537 and the acid/base residue Glu461 impose necessary constraints on any catalytically productive X-gal pose. Of 21 curated LacZ structures, 11 entered X-gal production docking — eight primary and three withheld from every tuning decision — under a hierarchical scheme that prevents redundant subunits, seeds and closely related structures from being counted as independent agreement; the remaining ten were retained as structural context only. A three-part catalytic geometry gate, calibrated on crystallographic complexes, was frozen before production docking. Contact consensus among the mechanism-selected poses was high and transferred to the withheld structures: heavy-contact and polar-proximity Spearman correlations were 0.854 and 0.870, with cosine similarities of 0.948 and 0.908. The catalytic pair was contacted in nearly every selected pose. Yet none of the 7,902 exported poses satisfied the complete gate in either partition, although 20% of mechanism-selected 1JZ7 native-ligand redocking poses cleared it in each receptor arm. Reproducible contact consensus is therefore insufficient on its own to establish catalytic plausibility.

Research Resource Identifiers (RRIDs): AutoDock Vina (RRID:SCR_011958); RCSB Protein Data Bank (RRID:SCR_012820).

## 1. Introduction

Interaction fingerprints are used to describe protein–ligand contacts, compare docking poses and prioritize candidate binding modes [1, 2]. When the same residue contacts recur across receptor conformations, random seeds or related structures, it is tempting to interpret such agreement as evidence that a predicted binding mode is correct. Ensemble docking, which evaluates a ligand against multiple receptor conformations, makes the inference particularly relevant: it supplies many apparently independent observations whose agreement can be counted.

There are two reasons to doubt that agreement reports what practitioners take it to report. The first is statistical. The objects being counted are not independent. Crystallographic subunits belong to one assembly, random seeds belong to one search, and closely related depositions often differ by a mutation or a soaked ligand rather than by any meaningful conformational state. Pooling them inflates apparent consensus in proportion to the redundancy of the ensemble rather than in proportion to the evidence [3–5]. The second reason is geometric. Consensus is normally measured inside a search box that has already been placed on the known pocket, so a floor of contact agreement is imposed by the experimental design before any docking is performed. Ensemble-reduction and receptor-selection studies have addressed the first concern by asking how to sample receptors efficiently and how large an ensemble needs to be [6, 7]. Neither concern, however, can be assessed without a case in which the plausibility of the underlying poses can be judged independently of the consensus itself.

A related failure has recently been quantified one level below the ensemble. In a controlled crystallographic benchmark of twenty human monoamine oxidase B complexes, AutoDock Vina placed a pose within 2 Å of the crystallographic ligand in every complex, yet ranked such a pose first in only fourteen of them under its dry-receptor condition, and its affinity estimate was at best weakly associated with pose accuracy [8]. The deficiency there is in selection rather than in sampling: the correct answer is present in the output and is not chosen. That benchmark concerns a single receptor and a ligand whose crystallographic pose is known, and it asks whether the correct pose is ranked first. The question asked here sits one level above it and differs in kind: when no crystallographic pose exists and the only available evidence is that many receptor structures agree, is that agreement evidence that the consensus pose is right at all?

That test is rarely possible. Establishing whether a docked pose is right normally requires an experimental complex of the same ligand with the same protein; where such a complex exists, the study becomes a redocking exercise whose answer is already available, and where it does not exist, pose correctness is exactly the unknown that consensus is being invoked to settle. The inference therefore survives largely because the conditions needed to falsify it do not usually arise.

LacZ supplies those conditions. Its retaining double-displacement mechanism is understood in structural detail: Glu537 is the catalytic nucleophile that attacks the anomeric carbon, and Glu461 is the acid/base residue that protonates the departing glycosidic oxygen [9–11]. A pose of X-gal that is positioned for catalysis must therefore place C1 within reach of the Glu537 carboxylate and O1 within reach of the Glu461 carboxylate, at a chemically sensible attack angle. These are necessary conditions for a productive pose rather than a specification of a unique, experimentally validated binding mode; but because they are necessary, a pose that violates them cannot be productive.

They can be written down in advance, without a crystallographic X-gal complex and without fitting anything to the docking output. The specification can also be checked, because crystallographic complexes of related galactosides allow the criteria to be calibrated on poses whose geometry is known to be productive. LacZ is thus not an arbitrary demonstration system but one of the few targets at which the question can be asked at all.

We asked one question: does residue-contact consensus across a receptor ensemble indicate that the underlying poses are catalytically plausible? Answering it required three design commitments, each of which exists to keep the measurement of consensus honest rather than to propose a new docking method. First, poses were aggregated through an explicit dependence hierarchy — pose, seed, active site or conformational state, PDB structure, structural family, ensemble — so that redundant observations could not manufacture agreement; structural families were defined from receptor geometry alone, before any X-gal docking outcome was available. Second, a three-part catalytic geometry gate was calibrated on crystallographic complexes and then frozen before production docking, so that no criterion could be relaxed in response to the result. Third, three recently determined structures were withheld from every tuning decision, so that both the consensus measurement and the geometry verdict could be tested out of sample.

The answer is that the two dissociate. Contact consensus was high and transferred to the withheld structures, while not one of 7,902 exported poses met the frozen geometry gate — a gate that mechanism-selected 1JZ7 native-ligand redocking does clear. Consensus alone was therefore insufficient, in this system, to establish catalytic plausibility.

## 2. Computational Methods

### 2.1 Receptor curation and structural diversity

Twenty-one LacZ structures were included in the structural curation: 1DP0, 1JYX, 1JZ2, 1JZ3, 1JZ4, 1JZ5, 1JZ7, 4V40, 1JYW, 1JZ8, 3CZJ, 3VDB, 3VD3, 3VD4, 3MUZ, 1PX4, 3DYO, 3E1F, 6DRV, 9Y45, 28YO. The tetrameric biological assembly was retained for each structure. 1DP0 served as the sequence and coordinate reference, but was not assumed to be the optimal receptor for every ligand. Receptor chains were aligned through the central TIM-barrel domain (reference residues 334–627). Structural descriptors included the active-site core (reference positions 201, 418, 460, 461, 502, 503, 537, 540, 568, 601, 604, and 999), the mobile 794–804 loop, and the neighboring-subunit 272–288 loop. Phase-1 pairwise active-site distances were computed at this stage and used later for structural-family definition, independently of any X-gal outcome.

### 2.2 Receptor-state preparation

Each tetramer contributed four nested active-site receptor states, yielding up to 84 site states. For each PDB, a protein-only receptor and a protein-plus-observed-Na/Mg structural variant were generated. Missing ions were not transplanted between structures. Crystallographic waters and ligands were removed from docking receptors but inventoried; waters within 4 Å of the active-site region were catalogued. Search boxes were 24 Å cubes. The box center was derived from a nearby substrate-like crystallographic ligand when available, otherwise from the catalytic-pocket centroid.

Within-PDB active-site clustering was retained for later conformation-balanced aggregation and was not treated as an independent top-level vote.

### 2.3 Study partitions

The primary mechanistic ensemble comprised 1DP0, 1JYX, 1JZ2, 1JZ3, 1JZ4, 1JZ5, 1JZ7, 4V40. Structures 1JYW, 1JZ8, 3CZJ, 3VDB, 3VD3, 3VD4, 3MUZ, 1PX4, 3DYO, 3E1F were retained as structural context only: they informed the structural curation and the receptor-distance matrix but were excluded from X-gal production docking, and no result reported here depends on them. The modern structures 6DRV, 9Y45, 28YO were reserved for held-out validation and were not used to tune the productive gate, docking settings, structural families, or interaction thresholds. X-gal production docking was therefore performed for 11 of the 21 curated structures: the eight primary and the three held-out structures, yielding 6,324 and 1,578 exported pose-score rows respectively, 7,902 in total (Fig. 1).

**Figure 1.**
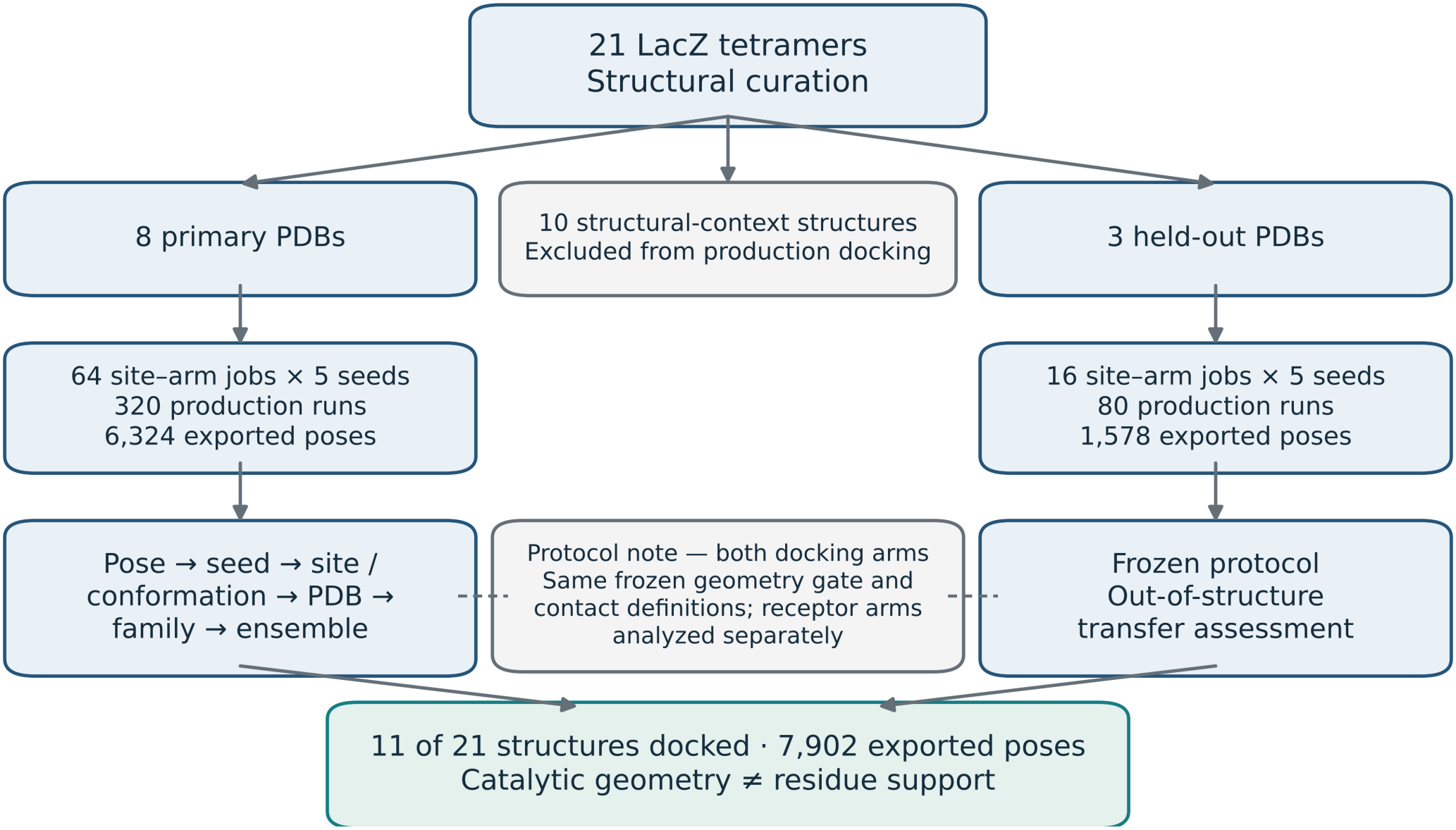
Study design. Twenty-one tetrameric LacZ structures were structurally curated and partitioned into eight primary structures, ten retained as structural context and excluded from X-gal production docking, and three withheld from all tuning. Production docking was performed for the 11 primary and held-out structures only. The two receptor arms were analyzed separately, with poses nested within seeds, site/conformation states, PDB structures and structural families in the primary analysis. Structural families and the catalytic geometry gate were frozen before production docking, and held-out structures were evaluated under the frozen protocol without further tuning.

### 2.4 Calibration and freezing of the catalytic geometry gate

Before X-gal production docking, the mechanism-aware pose rule was calibrated internally using the crystallographic 1JZ5 and 1JZ7 complexes. Nonproductive 1JYX and the E537Q perturbation controls 1JYW and 1JZ8 were excluded from gate tuning; the covalent intermediates 1JZ2–1JZ4 were not treated as ordinary noncovalent redocking benchmarks. The productive gate required: (i) minimum Glu537 side-chain O to anomeric C1 distance of 2.50–3.50 Å; (ii) minimum Glu461 carboxyl O to glycosidic O1 distance of 2.20–3.30 Å; and (iii) Glu537-O–C1–O1 angle of 90–135°. Pose ranking was lexicographic: number of productive conditions satisfied (descending), normalized distance outside the intervals (ascending), Vina score (ascending), and original Vina rank (ascending). Crystallographic RMSD, Na–O6 distance, and contact fingerprints were excluded from ranking. Calibration evaluated fixed-frame whole-ligand RMSD ≤ 2 Å for energy-ranked and mechanism-ranked poses, with RMSD excluded from the ranking itself. The three intervals and the ranking rule were then frozen and were not modified at any later stage.

### 2.5 X-gal preparation and docking

X-gal was prepared from the frozen PubChem stereochemical definition (CID 65181; formula C14H15BrClNO6) [12]. Receptors were protonated with PDB2PQR/PROPKA using the AMBER force field at pH 6.5 [13–16] and converted with Meeko [17]. Standard Vina protein-only docking formed the baseline. Where crystallographic Mg was observed, a separate observed-Mg sensitivity arm was prepared; sodium was not supplied to standard Vina and was reserved for post-docking geometry auditing [18, 19].

Production docking used AutoDock Vina 1.2.7 with exhaustiveness 32, 20 requested modes, a 6.0 kcal/mol energy range, and the five fixed random seeds 104729, 130363, 155921, 181081, 205759. The primary design comprised 64 active-site/receptor-arm jobs and 320 seed-level runs, yielding 6,324 pose-score rows.

### 2.6 Mechanistic selection and the dependence hierarchy

Every exported pose was mapped graph-theoretically to the frozen X-gal reference so that C1, O1, and O6 were identified independently of atom-export order. The frozen productive-geometry descriptors were calculated in the receptor coordinate frame. One mechanism-ranked pose was retained per seed. Protein-only and observed-Mg receptor arms were treated as correlated sensitivity branches, not independent votes.

The aggregation hierarchy was pose → seed → active site/conformation → PDB → structural family → ensemble. Site-level summaries were collapsed to PDB level by averaging seeds within each site, sites within each frozen conformation cluster, and clusters with equal weight within a PDB; equal-site weighting was retained as a sensitivity analysis. The purpose of the hierarchy is to prevent the same evidence from being counted more than once when consensus is measured; it is not offered as an improvement over other averaging schemes.

### 2.7 Structural-family freeze and ensemble weighting

Structural families were defined from the Phase-1 receptor-distance matrix only. Deterministic average-linkage clustering was evaluated for k = 2–6 using the precomputed-distance silhouette. The frozen solution was k = 2 with mean silhouette = 0.4905. The families were: F1: 1DP0, 1JYX, 1JZ4, 1JZ7, 4V40 F2: 1JZ2, 1JZ3, 1JZ5

Families received equal weight, and PDB structures received equal weight within family. Thus, each PDB in F1 had weight 0.10 and each in F2 had weight 1/6 for complete metrics. The weights balance structural families and do not estimate physical populations. Descriptive 95% percentile intervals used 10,000 bootstrap resamples of PDBs within frozen structural families, conditional on the chosen structures and family assignments.

### 2.8 Diversity, disagreement, and sensitivity to receptor choice

Structural diversity and output disagreement were compared with Spearman Mantel correlations [20] between Phase-1 receptor distances and absolute z-scaled PDB-output disagreement, using 10,000 label permutations. Benjamini–Hochberg false-discovery-rate correction [21] was applied globally across all defined tests; within-arm correction was retained only as a secondary sensitivity analysis.

Sensitivity to receptor choice was quantified as the family-weighted single-PDB RMS deviation from the ensemble divided by the RMS change in the ensemble under leave-one-PDB-out deletion. For a scalar metric, the numerator is the weighted RMS deviation of PDB means about the family-balanced mean; the denominator is the unweighted RMS of the changes across PDB deletion trials, retaining equal family weights after each deletion. Missing observations are excluded from means; for Na–O6, deletion of the PDB lacking this measurement is retained as a zero-change trial. Ratios with zero denominator are undefined. This quantity describes how far an individual receptor can move a conclusion relative to how far the aggregate moves when that receptor is removed. It is a description of the aggregate, not an accuracy metric, and it has an analytical reference: for an unweighted mean of n complete, nonconstant observations the ratio is exactly n − 1, or seven for eight PDB structures. Observed values are therefore interpretable only as metric-specific descriptions and cannot by themselves demonstrate that family balancing outperforms ordinary averaging.

### 2.9 Residue-level interaction consensus

For selected poses, a heavy contact was defined as any protein heavy atom within 4.0 Å of any X-gal heavy atom. Polar proximity was defined as a protein O/N/S atom within 3.5 Å of an X-gal O/N/S atom. Polar proximity was not interpreted as a hydrogen bond.

Residues were normalized across active sites as SELF:RESNAME

<position> for the catalytic owner chain or OTHER:RESNAME

<position> for another tetramer chain. Contact support was aggregated seed → site/conformation → PDB → structural family → ensemble. Contact support was therefore computed over the mechanism-selected poses, one per seed, and not over the full set of exported poses on which the catalytic geometry assessment was performed. Support denotes model consensus, not biological occupancy.

### 2.10 Held-out validation

Held-out production docking used the frozen X-gal, receptor-preparation rules, search boxes, seeds, Vina settings, and mechanistic rank. Sixty protein-only runs and twenty 9Y45 observed-Mg sensitivity runs were completed, producing 1,578 pose-score rows. Sequence auditing showed that the deposited held-out numbering was shifted by one residue relative to the canonical LacZ reference at the catalytic pair; sequence mapping established canonical Glu461 → deposited GLU462 and canonical Glu537 → deposited GLU538 in all 12 held-out active sites. This correspondence was frozen without using docking outcomes.

Held-out mechanistic analysis used the same productive gate and ranking. Interaction support was converted to canonical LacZ numbering by sequence alignment to 1DP0. Protein-only held-out interaction support was aggregated with equal weighting of the four sites within each PDB and equal weighting of the three held-out PDBs. 9Y45 observed-Mg remained a sensitivity arm rather than an additional PDB vote.

### 2.11 Transfer metrics

Primary family-balanced protein-only residue-support vectors were compared with held-out equal-PDB protein-only vectors over the union of canonical residue keys, assigning support zero where a residue contact was absent. Descriptive transfer metrics included Pearson correlation, Spearman rank correlation, mean absolute difference, root-mean-square difference, cosine similarity, and top-10 and top-15 overlap. Conventional correlation p-values were not used because residue contacts within a single protein pocket are structurally dependent rather than independent experimental replicates.

### 2.12 Use of artificial intelligence tools

Generative artificial-intelligence tools were used in preparing this work. ChatGPT (OpenAI) assisted with code development and debugging, organization of the analytical workflow, and figure-production code. Claude (Anthropic) assisted with drafting, restructuring and editing of the manuscript, including the framing of the research question and the organization of the argument, and with checking bibliographic records. All scientific results, numerical values, thresholds and study partitions reported here were produced by the computational protocol described above and were neither generated nor altered by any AI tool. AI-assisted output was treated as draft material or technical guidance and not as independent scientific evidence. The authors reviewed all AI-assisted output and are responsible for the accuracy and integrity of the submitted work. No AI tool is listed as an author.

## 3. Results

### 3.1 The frozen gate recovers crystallographic catalytic geometry and is clearable by docked poses

All eight native active-site geometries in the two calibration PDB structures, 1JZ5 and 1JZ7, satisfied the three gate criteria. The gate therefore accepts the geometry that catalysis is known to require.

The gate is also attainable by docked rather than crystallographic poses, which is the property that makes a negative X-gal result interpretable. In the archived Phase-3G Vina comparisons (20 site-seed units per PDB and receptor arm), energy-top-ranked pose recovery within 2 Å was 0% for both calibration structures in both receptor arms, whereas mechanistic reranking recovered 85% of 1JZ7 poses in each arm, together with 0% of 1JZ5 protein-only poses and 10% of 1JZ5 observed-Mg poses. Among mechanism-selected 1JZ7 poses, 20% met the full gate in either arm. A docked native-ligand pose can thus clear all three criteria under exactly the protocol later applied to X-gal. Recovery was nonetheless ligand- and receptor-dependent, so the gate is an operational screening criterion rather than a validated universal predictor of catalytic competence (Supporting Information Tables S6–S7).

### 3.2 No pose in the ensemble satisfies the catalytic geometry gate

For the family-balanced protein-only primary ensemble, the full-gate fraction was 0.000. Mean Vina score was −6.827 kcal/mol and mean productive conditions passed was 1.425 of 3, with mean geometry d(Glu537-O–C1) = 5.169 Å, d(Glu461-O–O1) = 3.453 Å, and Glu537-O–C1–O1 angle = 105.95°. None of the 6,324 exported primary poses satisfied the full gate.

The observed-Mg sensitivity arm behaved similarly. Mean Vina score was −6.865 kcal/mol, mean productive conditions passed was 1.580 of 3, and the full-gate fraction again was 0.000, with d537 = 5.095 Å, d461 = 3.349 Å, and angle = 105.11°. Mg-associated receptor states altered several docking descriptors but did not produce an ensemble-level productive geometry (Figure 2; Table 1).

**Figure 2.**
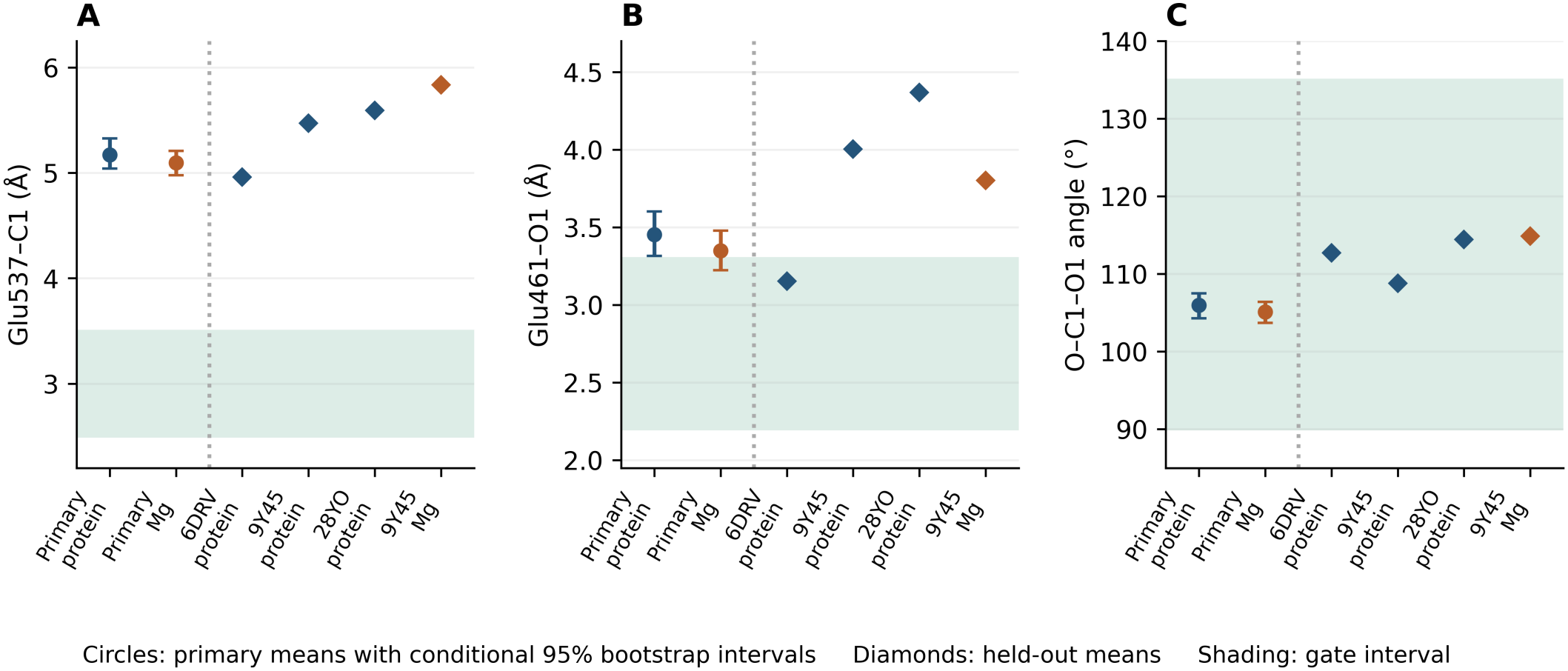
Catalytic geometry in primary and held-out receptor states. (A) Glu537-O–C1 distance relative to the frozen 2.50–3.50 Å interval. (B) Glu461-O–O1 distance relative to the frozen 2.20–3.30 Å interval. (C) Glu537-O–C1–O1 angle relative to the frozen 90– 135° interval. Circles show family-balanced primary means with conditional 95% PDB bootstrap intervals; diamonds show individual held-out PDB and receptor-arm means. Shading indicates the prespecified gate intervals, not confidence regions. The plotted Glu537–C1 means lie outside the prespecified interval in both partitions.

**Table 1.** Family-balanced primary-ensemble mechanistic summary.

| **Receptor arm** | **Metric** | **Estimate** | **95% CI** |
|---|---|---|---|
| Observed Mg | Vina score (kcal/mol) | -6.865 | -7.209 to -6.598 |
| Observed Mg | Conditions passed (of 3) | 1.580 | 1.468 to 1.698 |
| Observed Mg | Full-gate fraction | 0.000 | 0.000 to 0.000 |
| Observed Mg | Glu537–C1 (Å) | 5.095 | 4.977 to 5.208 |
| Observed Mg | Glu461–O1 (Å) | 3.349 | 3.224 to 3.479 |
| Observed Mg | Angle (°) | 105.110 | 103.707 to 106.416 |
| Protein only | Vina score (kcal/mol) | -6.827 | -7.120 to -6.581 |
| Protein only | Conditions passed (of 3) | 1.425 | 1.310 to 1.570 |
| Protein only | Full-gate fraction | 0.000 | 0.000 to 0.000 |
| Protein only | Glu537–C1 (Å) | 5.169 | 5.041 to 5.326 |
| Protein only | Glu461–O1 (Å) | 3.453 | 3.316 to 3.602 |
| Protein only | Angle (°) | 105.951 | 104.290 to 107.490 |

Conformation-balanced aggregation; eight PDB structures, two frozen families; 10,000 PDB bootstrap resamples within family. Values rounded for display. The full-gate fraction is zero in both receptor arms. The intervals are conditional on the frozen families and the observed PDB sample; a zero-width full-gate interval is not a population-level bound.

The held-out partition reproduced the verdict. All four held-out PDB and receptor-arm summaries had a full-gate fraction of zero. Across the three protein-only held-out structures, mean productive conditions passed was 1.30 of 3, d(Glu537-O–C1) was 5.34 Å, d(Glu461-O–O1) was 3.84 Å, the catalytic angle was 111.98°, and mean Vina score was −7.00 kcal/mol (Table 2). None of the 1,578 exported held-out poses satisfied the full gate. The Glu537–C1 distance was the dominant geometric limitation in both partitions: the nucleophile sits roughly 1.6–2.3 Å further from the anomeric carbon, across receptor states, than productive geometry allows, a gap larger than can be attributed to rounding or to the width of the prespecified interval.

**Table 2.** Held-out mechanistic summary.

| **PDB** | **Arm** | **Seeds** | **Gate frac.** | **Conditions** | **d537 (Å)** | **d461 (Å)** | **Angle (°)** | **Score** |
|---|---|---|---|---|---|---|---|---|
| 28YO | Protein | 20 | 0.000 | 1.000 | 5.592 | 4.369 | 114.438 | -7.118 |
| 6DRV | Protein | 20 | 0.000 | 1.900 | 4.960 | 3.152 | 112.698 | -6.952 |
| 9Y45 | Mg | 20 | 0.000 | 1.050 | 5.834 | 3.803 | 114.884 | -7.339 |
| 9Y45 | Protein | 20 | 0.000 | 1.000 | 5.470 | 4.005 | 108.798 | -6.932 |

Distances in Å; angle in degrees; score in kcal/mol. Conditions = mean number of productive criteria passed (of 3). Each row contains 20 selected seed-level poses. The full-gate fraction is zero for every held-out structure and receptor arm.

### 3.3 Contact consensus is high and transfers to withheld structures

Although no exported pose satisfied the complete gate, the mechanism-selected poses on which the contact analysis was performed agreed closely with one another about which residues they touched. The highest primary protein-only heavy-contact supports were SELF:ASN102, SELF:GLU461, SELF:TRP999, SELF:HIS418, SELF:GLU537, SELF:TYR503, SELF:ASP201 and SELF:TRP568. The strongest polar-proximity residues were SELF:GLU461, SELF:GLU537, SELF:TYR503, SELF:HIS540, SELF:ASP201, SELF:ASN604, SELF:MET502 and SELF:ASN102. Both lists are dominated by the catalytic machinery, which is the pattern a practitioner would ordinarily read as confirmation.

This agreement transferred to the structures withheld from all tuning. Heavy-contact support gave Pearson r = 0.821, Spearman ρ = 0.854, cosine similarity = 0.948, MAE = 0.168, RMSE = 0.233, top-10 overlap 9/10, and top-15 overlap 13/15. Polar-proximity support gave Pearson r = 0.837, Spearman ρ = 0.870, cosine similarity = 0.908, MAE = 0.134, RMSE = 0.190, top-10 overlap 8/10, and top-15 overlap 13/15 (Figure 3; Table 3).

**Figure 3.**
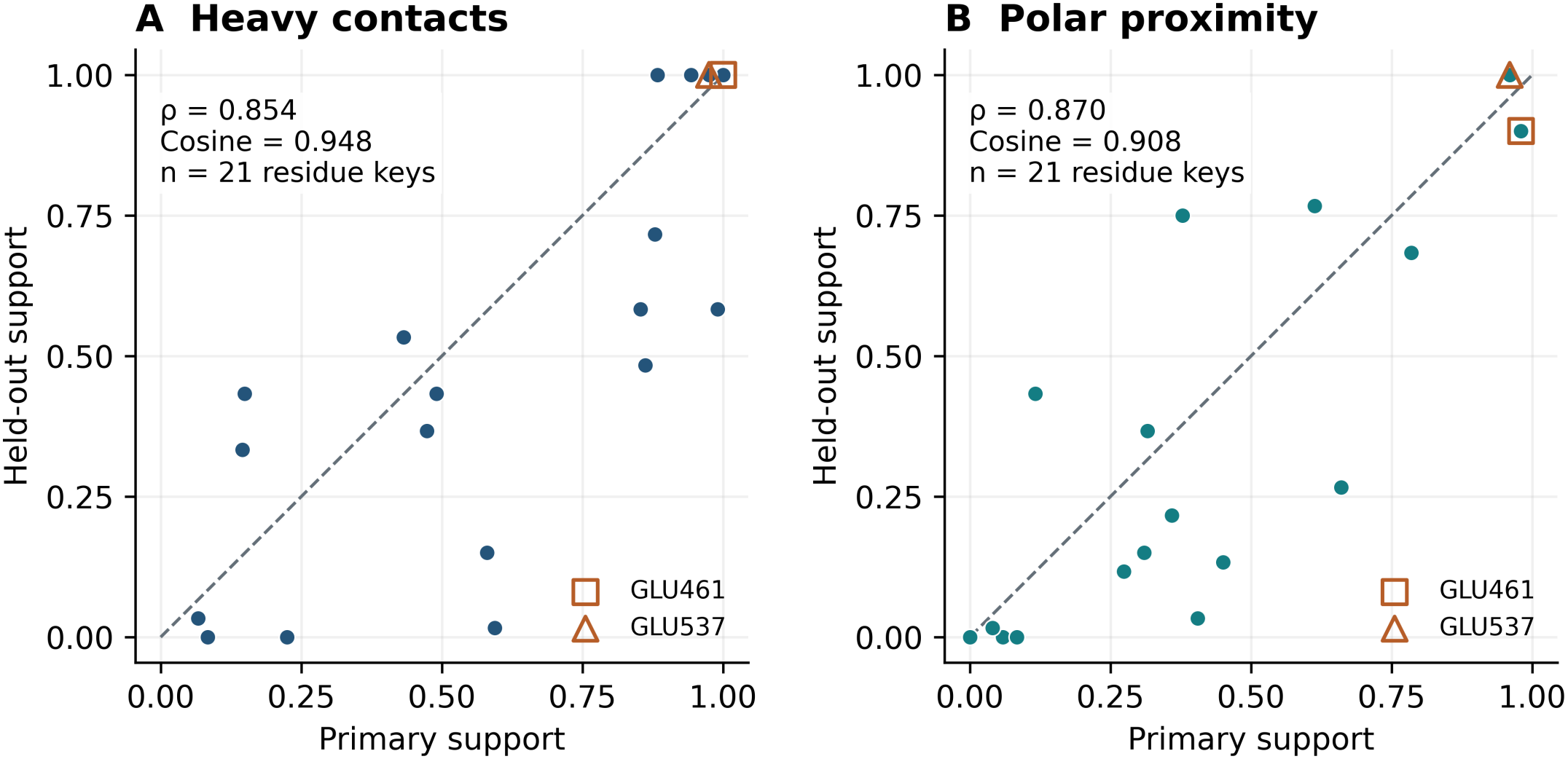
Transfer of residue-level interaction support from the primary to the held-out ensemble. (A) Heavy-contact support using a 4.0 Å protein–ligand heavy-atom cutoff. (B) Polar-proximity support using a 3.5 Å O/N/S proximity criterion. Support is model consensus in residue localization rather than biological occupancy or evidence of pose accuracy. The diagonal denotes equal support. Support is computed over the mechanism-selected poses, one per seed. Open square and triangle mark Glu461 and Glu537, the two residues that define the catalytic geometry criteria; coincident points may overlap.

**Table 3.** Primary-to-held-out residue-support transfer.

| **Channel** | **Residues** | **Pearson r** | **Spearman ρ** | **MAE** | **RMSE** | **Cosine** | **Top 10** | **Top 15** |
|---|---|---|---|---|---|---|---|---|
| Heavy | 21 | 0.821 | 0.854 | 0.168 | 0.233 | 0.948 | 9/10 | 13/15 |
| Polar | 21 | 0.837 | 0.870 | 0.134 | 0.190 | 0.908 | 8/10 | 13/15 |

Support vectors compared over the union of canonical residue keys. Deterministic contact-key tie-break used for top-k lists. Full residue-level data are retained in

The catalytic pair was the most stable feature of all. Heavy-contact support for SELF:GLU461 was 1.000 in both the primary and held-out ensembles, and SELF:GLU537 was 0.975 and 1.000 respectively. Polar-proximity support was 0.980 versus 0.900 for GLU461 and 0.960 versus 1.000 for GLU537. The two residues that define the catalytic criteria the ensemble never collectively satisfies are therefore the two whose contact support is most nearly perfect and most reproducible across receptor structures. This is the dissociation the study was designed to detect.

### 3.4 The dissociation does not depend on the aggregation choices

Outcome-independent structural clustering selected k = 2 families with mean silhouette 0.4905. Across the evaluated docking and mechanistic outputs, the ratio of single-PDB RMS deviation to leave-one-PDB-out ensemble shift ranged from 5.00 to 18.03; the ratio is undefined for the constant zero full-gate fraction. These values describe how much an individual receptor structure can move a conclusion, and they are reported against the analytical reference of seven for an eight-structure unweighted mean rather than as evidence that family balancing is superior (Figure 4; Supporting Information Tables S2– S3).

**Figure 4.**
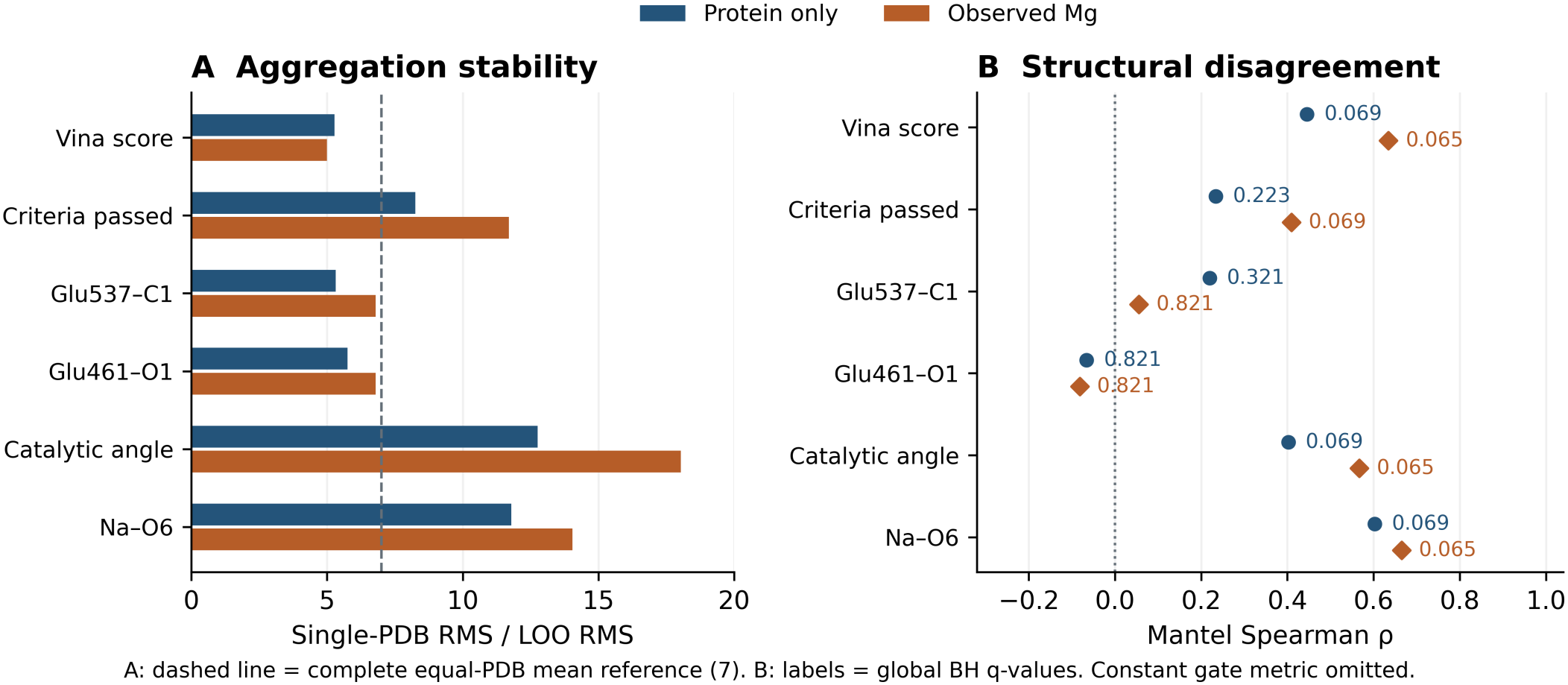
Sensitivity to receptor choice and structural-disagreement analysis. (A) Ratio of family-weighted single-PDB RMS deviation to leave-one-PDB-out ensemble RMS shift. (B) Mantel Spearman correlations between Phase-1 structural distance and PDB-level output disagreement with global Benjamini–Hochberg q-values. The dashed reference at seven is the analytical equal-PDB mean ratio for eight complete, nonconstant observations, not a comparator measured for the family-balanced estimator. The constant full-gate fraction is omitted from both panels because the ratio and correlation are undefined for a constant.

The primary global multiplicity correction covered 12 defined Mantel tests. Seven had nominal p < 0.05, but none survived global BH-FDR correction at q < 0.05, and three survived only the secondary within-arm correction. Associations between structural diversity and output disagreement are therefore suggestive at most and are not relied upon here.

The dissociation itself is insensitive to these choices. The full-gate fraction is zero in every arm, every structural family, every held-out structure, and under equal-site as well as conformation-balanced weighting, because it is zero for every individual pose; no weighting scheme can change a count of zero out of 7,902. Contact consensus, by contrast, is high under both weighting schemes for which it is reported: family-balanced weighting in the primary ensemble and equal-PDB weighting in the held-out set. The dissociation is therefore a property of the docking output rather than an artefact of the aggregation rule.

## 4. Discussion

The central result is that two quantities routinely treated as interchangeable came apart completely. Residue-contact support for X-gal was high, was dominated by the catalytic residues, and transferred to three structures withheld from every tuning decision, with rank correlations near 0.86 and cosine similarities above 0.9. Over the full set of 7,902 exported poses, which includes the mechanism-selected poses on which the contact analysis was performed, the prespecified catalytic geometry gate was satisfied by none. Had this study reported only the consensus analysis — as a large applied literature does — it would have concluded that ensemble docking had identified a reproducible and mechanistically sensible binding mode for X-gal. The geometry analysis shows that such a conclusion would have been unwarranted.

The asymmetry has a straightforward explanation. Contact support asks which residues lie within 4.0 Å of the ligand, a question answered by the ligand’s location in a pocket whose boundaries are fixed by the protein fold. Catalytic plausibility asks where one atom of the ligand sits relative to one atom of one side chain, a question answered by orientation. A pocket as enclosed as the LacZ active site constrains location tightly and orientation hardly at all, so the first question can be answered consistently across receptor structures while the second is satisfied in none of them. Contact consensus measures convergence of localization; on its own it was insufficient here to establish catalytic orientation.

This bears directly on how consensus is used. Interaction fingerprints are used to compare candidate poses and prioritize binding modes [1, 2]. The distinction between prioritization and validation is particularly important when experimental pose data are unavailable. The present result does not show that consensus is always uninformative, but it does show that consensus can be high, reproducible, out-of-sample stable, and concentrated on the mechanistically relevant residues while no underlying pose satisfies the prespecified catalytic geometry gate. An argument form that cannot distinguish that case from a correct result is not a validation. Recent assessments of docking reproducibility and physical plausibility reach a compatible conclusion from other directions, stressing that pose and score alone are insufficient and that explicit independent criteria are required [22, 23]. Pose-selection benchmarking points the same way from below: where the crystallographic answer is known, Vina’s output contains a near-native pose far more often than its ranking selects one [8], so the weak link is the decision about which pose to believe. Consensus across receptor structures is one of the devices used to make that decision when no crystallographic answer exists, and the present result shows that it can be confidently wrong. The contribution here is to supply a case in which the independent criterion and the consensus measure were applied to the same mechanism-selected poses and disagreed.

Three features of the design are what allow the disagreement to be read as informative rather than as an artefact. First, the gate was calibrated and frozen before production docking, and it is demonstrably clearable: all eight native calibration geometries passed, and 20% of mechanism-selected 1JZ7 native-ligand redocking poses passed in each receptor arm under the same protocol later applied to X-gal. A zero therefore reflects the poses, not an unattainable criterion. Second, the dependence hierarchy prevents the consensus figure from being inflated by redundant subunits, seeds and near-duplicate depositions; the high agreement reported here survives that deflation. Third, the held-out structures test both measurements out of sample under a frozen protocol, and they reproduce the separation rather than merely reproducing a mean.

Several alternative readings were examined and do not account for the result. Prelocalized search boxes and geometry-first pose ranking both raise the floor on contact agreement, so the consensus values should be read as conditional on the search and selection protocol rather than as independent binding-site discovery; this inflates consensus, however, and therefore strengthens rather than weakens the dissociation. The observed-Mg branch changed scores and contacts in some structures but was correlated with its protein-only counterpart and restored no productive geometry, so the result is an arm-associated sensitivity effect and not a causal claim about Mg. The reduction in deletion sensitivity is a property of averaging rather than evidence that the family-balanced estimator is more accurate, and it is reported against its analytical reference for that reason. The Mantel tests did not survive global FDR correction and are not load-bearing.

What the result does not establish is equally clear. The gate’s failure does not show that X-gal is not a substrate; it is of course hydrolysed by LacZ. It shows that rigid-receptor docking of X-gal into these receptors does not place the ligand in a catalytically competent arrangement, which is a statement about the method rather than about the chemistry. A productive arrangement plausibly requires local relaxation of protein, solvent, ion or protonation states that global rigid docking cannot represent. That interpretation is itself testable, by local relaxation or mechanistic simulation of the selected poses, and we regard it as the natural next step; it must be performed without retrospectively adjusting the present gate.

### 4.1 Implications for practice

Three recommendations follow for studies that use ensemble docking without experimental pose data. First, interaction-fingerprint agreement should be reported as a measure of localization consensus, and not described as validation, support, or confirmation of a binding mode. Second, where a target has mechanistic, structural or mutational constraints that a correct pose must satisfy, those constraints should be specified and frozen before production docking and reported alongside the consensus analysis, including when they fail; a gate that is only reported when it passes carries no information. Third, consensus counted over receptor structures should state the dependence structure of the ensemble, because subunits, seeds and near-duplicate depositions are not independent observations and agreement among them scales with ensemble redundancy rather than with evidence.

The analysis design used here — pose, seed, active site or conformation, PDB structure, structural family, ensemble, with correlated receptor arms handled separately — is portable to other targets and is not specific to LacZ or to AutoDock Vina. Whether the dissociation itself generalizes is an open question that other systems with mechanistically defined pose criteria could answer, and we would expect its magnitude to depend on how tightly the pocket constrains location relative to orientation.

## 5. Limitations

This study has several limitations. AutoDock Vina uses a simplified scoring function and a rigid-receptor representation, and a productive catalytic arrangement may require relaxation that this representation cannot provide; the geometry result is therefore specific to rigid-receptor docking with this scoring function. Interaction support is a model-consensus quantity rather than a thermodynamic occupancy or equilibrium population, and polar proximity is defined geometrically and is not a formal hydrogen-bond assignment. The three held-out structures provide out-of-structure validation within LacZ and do not constitute an out-of-target, out-of-ligand, or large independent experimental benchmark. The native-ligand calibration was internal and its recovery was uneven, so failure of the gate cannot establish biochemical inactivity. The structural-diversity and output-disagreement Mantel tests do not survive global FDR correction and are not used as confirmatory evidence. The bootstrap intervals are conditional on two fixed families containing only five and three primary structures and do not quantify uncertainty in the clustering, in receptor preparation, or in the broader receptor population; a zero-width interval for an all-zero gate fraction describes the observed resampling distribution and does not exclude productive poses outside the sampled set. The study evaluates robustness and transferability rather than supervised predictive accuracy, because no single experimental X-gal pose serves as ground truth across the ensemble. Prelocalized search boxes and mechanism-based pose ranking contribute to contact agreement, and a systematic comparison with competing averaging or pose-selection strategies was outside the study scope.

## 6. Conclusions

Residue-contact consensus and catalytic plausibility are dissociable in ensemble docking. In LacZ, X-gal contact support was high, concentrated on the catalytic residues, and transferred to three structures withheld from all tuning, while none of 7,902 exported poses satisfied a catalytic geometry gate that was frozen before production docking and that mechanism-selected 1JZ7 native-ligand redocking clears. Agreement among docked poses across a receptor ensemble therefore cannot on its own be taken as evidence that those poses are catalytically plausible. Where a target admits necessary mechanistic criteria for a productive pose, those criteria should be prespecified and reported whether or not they are met; where it does not, consensus should be described as what it measures, which is convergence of localization within a pocket rather than accuracy of binding mode.

## Statements and Declarations

### Data Availability Statement

The experimentally determined protein structures analyzed in this study are publicly available from the RCSB Protein Data Bank under accession codes 1JYW, 1DP0, 1JZ2, 1JZ3, 1JZ4, 1JZ5, 1JZ7, 1JZ8, 1JYX, 3CZJ, 3VDB, 3VD3, 3VD4, 3MUZ, 1PX4, 3DYO, 3E1F, 4V40, 28YO, 6DRV, and 9Y45. The X-gal chemical record is publicly available from PubChem (CID 65181). Supporting Information (Online Resource 1) contains residue-support, robustness, multiplicity, key-result, structural-family, native-ligand calibration and native-geometry tables. Derived docking outputs, analysis tables, protocol manifests, and scripts are available from the corresponding author upon reasonable request.

## Acknowledgments

No non-author contributions are acknowledged. The authors received no external funding for this work.

## Author Contributions

Ahmed Faris: Conceptualization, Methodology, Formal analysis, Visualization, Writing – original draft, Writing – review & editing, Project administration. Faraj Salem: Software. Ali Abdulla: Software. Rani Altoum: Investigation (molecular docking).

## Ethics Statement

Ethics approval was not required because this study involved only computational analyses of publicly available structural and chemical data and did not involve human participants, animals, or newly collected biological specimens.

Consent to participate and consent for publication are not applicable: the study involved no human participants, no personal data and no individual-level material.

## Table of Contents text

Docking across related protein structures can produce high, reproducible residue-contact consensus while no exported pose satisfies a prespecified catalytic geometry gate. For X-gal in β-galactosidase, contact patterns transferred to three withheld structures, yet none of 7,902 poses met the gate, which native-ligand redocking clears. Consensus alone is not validation.

