## Supplementary Information for "Residue-contact consensus does not imply catalytic plausibility: a dependence-aware test of pose agreement in ensemble docking of Escherichia coli β-galactosidase"


##### Scientific-freeze statement

All mechanistic thresholds, ranking rules, structural-family definitions, docking settings, contact definitions, and held-out validation rules were frozen before the corresponding outcome analyses. This Supporting Information compilation changes no scientific result.

##### Scope of the production experiment

Twenty-one LacZ structures were curated. X-gal production docking was performed for 11 of them — eight primary structures (6,324 exported poses) and three held-out structures (1,578 exported poses), 7,902 in total. The remaining ten structures were retained as structural context only and were excluded from production docking. Tables S6–S7 report the internal native-ligand calibration on 1JZ5 and 1JZ7.

### Table S1. Residue-level primary-to-held-out interaction transfer.

| interaction_channel | contact_key | primary_support | heldout_support | heldout_minus_primary |
| --- | --- | --- | --- | --- |
| heavy | OTHER:GLU281 | 0.2244444444444444 | 0.0 | -0.2244444444444444 |
| polar | OTHER:GLU281 | 0.0 | 0.0 | 0.0 |
| heavy | SELF:ASN102 | 1.0 | 1.0 | 0.0 |
| polar | SELF:ASN102 | 0.3783333333333333 | 0.75 | 0.3716666666666667 |
| heavy | SELF:ASN460 | 0.4316666666666666 | 0.5333333333333333 | 0.10166666666666674 |
| polar | SELF:ASN460 | 0.3155555555555556 | 0.3666666666666667 | 0.05111111111111111 |
| heavy | SELF:ASN604 | 0.58 | 0.15 | -0.42999999999999994 |
| polar | SELF:ASN604 | 0.45 | 0.1333333333333333 | -0.3166666666666667 |
| heavy | SELF:ASP201 | 0.9433333333333334 | 1.0 | 0.05666666666666664 |
| polar | SELF:ASP201 | 0.6127777777777778 | 0.7666666666666666 | 0.15388888888888885 |
| heavy | SELF:GLU416 | 0.1494444444444444 | 0.4333333333333333 | 0.28388888888888886 |
| polar | SELF:GLU416 | 0.1161111111111111 | 0.4333333333333333 | 0.3172222222222222 |
| heavy | SELF:GLU461 | 1.0 | 1.0 | 0.0 |
| polar | SELF:GLU461 | 0.98 | 0.9 | -0.07999999999999996 |
| heavy | SELF:GLU537 | 0.975 | 1.0 | 0.025000000000000022 |
| polar | SELF:GLU537 | 0.96 | 1.0 | 0.040000000000000036 |
| heavy | SELF:HIS391 | 0.4733333333333333 | 0.3666666666666667 | -0.10666666666666658 |
| polar | SELF:HIS391 | 0.2738888888888888 | 0.1166666666666666 | -0.1572222222222222 |
| heavy | SELF:HIS418 | 0.99 | 0.5833333333333334 | -0.4066666666666666 |
| polar | SELF:HIS418 | 0.0583333333333333 | 0.0 | -0.0583333333333333 |
| heavy | SELF:HIS540 | 0.8533333333333333 | 0.5833333333333334 | -0.2699999999999999 |
| polar | SELF:HIS540 | 0.6605555555555556 | 0.2666666666666666 | -0.39388888888888896 |
| heavy | SELF:LYS517 | 0.4905555555555556 | 0.4333333333333333 | -0.057222222222222285 |
| polar | SELF:LYS517 | 0.0399999999999999 | 0.0166666666666666 | -0.023333333333333296 |
| heavy | SELF:MET502 | 0.8788888888888889 | 0.7166666666666667 | -0.16222222222222227 |
| polar | SELF:MET502 | 0.405 | 0.0333333333333333 | -0.3716666666666667 |
| heavy | SELF:PHE512 | 0.0666666666666666 | 0.0333333333333333 | -0.0333333333333333 |
| polar | SELF:PHE512 | 0.0 | 0.0 | 0.0 |
| heavy | SELF:PHE601 | 0.8616666666666666 | 0.4833333333333334 | -0.3783333333333332 |
| polar | SELF:PHE601 | 0.31 | 0.15 | -0.16 |
| heavy | SELF:SER796 | 0.0833333333333333 | 0.0 | -0.0833333333333333 |
| polar | SELF:SER796 | 0.0833333333333333 | 0.0 | -0.0833333333333333 |
| heavy | SELF:TRP568 | 0.8833333333333333 | 1.0 | 0.1166666666666667 |
| polar | SELF:TRP568 | 0.3594444444444444 | 0.2166666666666666 | -0.1427777777777778 |
| heavy | SELF:TRP999 | 1.0 | 1.0 | 0.0 |
| polar | SELF:TRP999 | 0.0 | 0.0 | 0.0 |
| heavy | SELF:TYR503 | 0.975 | 1.0 | 0.025000000000000022 |
| polar | SELF:TYR503 | 0.7849999999999999 | 0.6833333333333332 | -0.10166666666666668 |
| heavy | SELF:VAL103 | 0.5938888888888889 | 0.0166666666666666 | -0.5772222222222223 |
| polar | SELF:VAL103 | 0.0 | 0.0 | 0.0 |
| heavy | SELF:VAL795 | 0.145 | 0.3333333333333333 | 0.18833333333333332 |
| polar | SELF:VAL795 | 0.0 | 0.0 | 0.0 |

#### Table S2. Hierarchical aggregation robustness.

| receptor_arm | metric | ensemble_estimate | family_weighted_single_pdb_RMS_deviation | LOO_RMS_shift | LOO_max_abs_shift | aggregation_robustness_ratio_singleRMS_over_LOORMS | interpretation |
|---|---|---|---|---|---|---|---|
| observed_Mg_only | score_mean | -6.865071666666667 | 0.4204258235573652 | 0.0841419500089109 | 0.1842916666666667 | 4.996625625063844 | larger ratio = family-balanced ensemble is less sensitive to deletion of one PDB than a single-PDB choice; not an accuracy metric |
| observed_Mg_only | conditions_mean | 1.58 | 0.3216105305075276 | 0.0274928968099033 | 0.0424999999999997 | 11.69794993707896 | larger ratio = family-balanced ensemble is less sensitive to deletion of one PDB than a single-PDB choice; not an accuracy metric |
| observed_Mg_only | full_gate_fraction | 0.0 | 0.0 | 0.0 | 0.0 | | larger ratio = family-balanced ensemble is less sensitive to deletion of one PDB than a single-PDB choice; not an accuracy metric |
| observed_Mg_only | d537_mean_A | 5.094683083452532 | 0.2058347754328311 | 0.030317946654059 | 0.0552703346248089 | 6.789205673507359 | larger ratio = family-balanced ensemble is less sensitive to deletion of one PDB than a single-PDB choice; not an accuracy metric |
| observed_Mg_only | d461_mean_A | 3.3490184565883863 | 0.2109010837173575 | 0.0310504614078195 | 0.0501773859833201 | 6.792204500518155 | larger ratio = family-balanced ensemble is less sensitive to deletion of one PDB than a single-PDB choice; not an accuracy metric |
| observed_Mg_only | angle_mean_deg | 105.10959559231522 | 5.695881652405591 | 0.315895913523177 | 0.5815491990199604 | 18.030881086366723 | larger ratio = family-balanced ensemble is less sensitive to deletion of one PDB than a single-PDB choice; not an accuracy metric |
| observed_Mg_only | NaO6_mean_A | 5.269002997520518 | 1.8228255877969823 | 0.1298424465376623 | 0.2722429317347572 | 14.038749549194996 | larger ratio = family-balanced ensemble is less sensitive to deletion of one PDB than a single-PDB choice; not an accuracy metric |
| protein_only | score_mean | -6.827283888888889 | 0.3883580755466324 | 0.073684295575273 | 0.1564513888888896 | 5.270567798940287 | larger ratio = family-balanced ensemble is less sensitive to deletion of one PDB than a single-PDB choice; not an accuracy metric |
| protein_only | conditions_mean | 1.4249999999999998 | 0.2590849281606323 | 0.0314058613160027 | 0.0562499999999999 | 8.24957244616681 | larger ratio = family-balanced ensemble is less sensitive to deletion of one PDB than a single-PDB choice; not an accuracy metric |
| protein_only | full_gate_fraction | 0.0 | 0.0 | 0.0 | 0.0 | | larger ratio = family-balanced ensemble is less sensitive to deletion of one PDB than a single-PDB choice; not an accuracy metric |
| protein_only | d537_mean_A | 5.169484886735017 | 0.2109642839573376 | 0.0396697170057102 | 0.0857377989091912 | 5.31801837474591 | larger ratio = family-balanced ensemble is less sensitive to deletion of one PDB than a single-PDB choice; not an accuracy metric |
| protein_only | d461_mean_A | 3.453301790991645 | 0.2058362618605849 | 0.0357516809002253 | 0.0616037057707976 | 5.757386972518188 | larger ratio = family-balanced ensemble is less sensitive to deletion of one PDB than a single-PDB choice; not an accuracy metric |
| protein_only | angle_mean_deg | 105.9511569821274 | 4.998658605320798 | 0.391937718685595 | 0.6702467908672531 | 12.75370643602339 | larger ratio = family-balanced ensemble is less sensitive to deletion of one PDB than a single-PDB choice; not an accuracy metric |
| protein_only | NaO6_mean_A | 5.1852454690867695 | 1.801195681363662 | 0.1528006963176198 | 0.3268033922747353 | 11.78787613388619 | larger ratio = family-balanced ensemble is less sensitive to deletion of one PDB than a single-PDB choice; not an accuracy metric |

#### Table S3. Structural-diversity/output-disagreement Mantel analysis with multiplicity correction.

| receptor_arm | metric | n_pdb | n_pairs | rho | permutation_p_two_sided | statistic_definition | permutations | p_nominal | q_BH_global | q_BH_within_arm | nominal_p_lt_0p05 | global_FDR_q_lt_0p05 | within_arm_FDR_q_lt_0p05 |
|---|---|---|---|---|---|---|---|---|---|---|---|---|---|
| observed_Mg_only | score_mean | 8 | 28 | 0.6343732895457033 | 0.0138986101389861 | Spearman Mantel correlation: structural distance vs absolute z-scaled output disagreement | 10000 | 0.0138986101389861 | 0.0651934806519348 | 0.0325967403259674 | True | False | True |
| observed_Mg_only | conditions_mean | 8 | 28 | 0.4095331289237858 | 0.038996100389961 | Spearman Mantel correlation: structural distance vs absolute z-scaled output disagreement | 10000 | 0.038996100389961 | 0.0687359835445027 | 0.0584941505849415 | True | False | False |
| observed_Mg_only | full_gate_fraction | 8 | 28 | | | Spearman Mantel correlation: structural distance vs absolute z-scaled output disagreement | 10000 | | | | False | False | False |
| observed_Mg_only | d537_mean_A | 8 | 28 | 0.0558292282430213 | 0.8209179082091791 | Spearman Mantel correlation: structural distance vs absolute z-scaled output disagreement | 10000 | 0.8209179082091791 | 0.8209179082091791 | 0.8209179082091791 | False | False | False |
| observed_Mg_only | d461_mean_A | 8 | 28 | -0.0815544608648056 | 0.7836216378362164 | Spearman Mantel correlation: structural distance vs absolute z-scaled output disagreement | 10000 | 0.7836216378362164 | 0.8209179082091791 | 0.8209179082091791 | False | False | False |
| observed_Mg_only | angle_mean_deg | 8 | 28 | 0.5670498084291188 | 0.0162983701629837 | Spearman Mantel correlation: structural distance vs absolute z-scaled output disagreement | 10000 | 0.0162983701629837 | 0.0651934806519348 | 0.0325967403259674 | True | False | True |
| observed_Mg_only | NaO6_mean_A | 7 | 21 | 0.6649350649350649 | 0.0087991200879912 | Spearman Mantel correlation: structural distance vs absolute z-scaled output disagreement | 10000 | 0.0087991200879912 | 0.0651934806519348 | 0.0325967403259674 | True | False | True |
| protein_only | score_mean | 8 | 28 | 0.4455391351943076 | 0.0400959904009599 | Spearman Mantel correlation: structural distance vs absolute z-scaled output disagreement | 10000 | 0.0400959904009599 | 0.0687359835445027 | 0.0801919808019198 | True | False | False |
| protein_only | conditions_mean | 8 | 28 | 0.2337777183601908 | 0.1486851314868513 | Spearman Mantel correlation: structural distance vs absolute z-scaled output disagreement | 10000 | 0.1486851314868513 | 0.2230276972302769 | 0.2230276972302769 | False | False | False |
| protein_only | full_gate_fraction | 8 | 28 | | | Spearman Mantel correlation: structural distance vs absolute z-scaled output disagreement | 10000 | | | | False | False | False |
| protein_only | d537_mean_A | 8 | 28 | 0.2200328407224958 | 0.2407759224077592 | Spearman Mantel correlation: structural distance vs absolute z-scaled output disagreement | 10000 | 0.2407759224077592 | 0.3210345632103455 | 0.288931106889311 | False | False | False |
| protein_only | d461_mean_A | 8 | 28 | -0.0656814449917898 | 0.7534246575342466 | Spearman Mantel correlation: structural distance vs absolute z-scaled output disagreement | 10000 | 0.7534246575342466 | 0.8209179082091791 | 0.7534246575342466 | False | False | False |
| protein_only | angle_mean_deg | 8 | 28 | 0.4022988505747126 | 0.0350964903509649 | Spearman Mantel correlation: structural distance vs absolute z-scaled output disagreement | 10000 | 0.0350964903509649 | 0.0687359835445027 | 0.0801919808019198 | True | False | False |
| protein_only | NaO6_mean_A | 7 | 21 | 0.6025974025974027 | 0.0243975602439756 | Spearman Mantel correlation: structural distance vs absolute z-scaled output disagreement | 10000 | 0.0243975602439756 | 0.0687359835445027 | 0.0801919808019198 | True | False | False |

### Table S4. Key-result numerical audit.

| result | value |
| --- | --- |
| heldout_full_gate_all_zero | 1.0 |
| heldout_protein_mean_conditions | 1.3 |
| heldout_protein_mean_d537_A | 5.340719100920135 |
| heldout_protein_mean_d461_A | 3.8423126686432023 |
| heldout_protein_mean_angle_deg | 111.97773190361197 |
| heldout_protein_mean_score_kcal_mol | -7.0004833333333325 |
| heavy_pearson_r | 0.820987929892146 |
| heavy_spearman_rho | 0.8542483406265279 |
| heavy_cosine_similarity | 0.948458995392066 |
| heavy_top10_overlap | 9.0 |
| polar_pearson_r | 0.837120925299511 |
| polar_spearman_rho | 0.8695697682099179 |
| polar_cosine_similarity | 0.9078356814617212 |
| polar_top10_overlap | 8.0 |
| mantel_defined_tests | 12.0 |
| mantel_nominal_p_lt_0.05 | 7.0 |
| mantel_global_BH_q_lt_0.05 | 0.0 |
| mantel_within_arm_BH_q_lt_0.05 | 3.0 |

#### Table S5. Frozen structural-family assignments.

| pdb_id | structural_family | family_size | within_family_pdb_weight | family_weight | ensemble_family_balanced_weight |
| --- | --- | --- | --- | --- | --- |
| 1DP0 | F1 | 5 | 0.2 | 0.5 | 0.1 |
| 1JYX | F1 | 5 | 0.2 | 0.5 | 0.1 |
| 1JZ4 | F1 | 5 | 0.2 | 0.5 | 0.1 |
| 1JZ7 | F1 | 5 | 0.2 | 0.5 | 0.1 |
| 4V40 | F1 | 5 | 0.2 | 0.5 | 0.1 |
| 1JZ2 | F2 | 3 | 0.3333333333333333 | 0.5 | 0.16666666666666666 |
| 1JZ3 | F2 | 3 | 0.3333333333333333 | 0.5 | 0.16666666666666666 |
| 1JZ5 | F2 | 3 | 0.3333333333333333 | 0.5 | 0.16666666666666666 |

#### Table S6. Internal native-ligand redocking calibration (Vina)

| PDB | Receptor arm | Site–seed units | Energy top-1 RMSD ≤ 2 Å | Mechanistic RMSD ≤ 2 Å | Any-mode RMSD ≤ 2 Å | Selected full gate |
| --- | --- | --- | --- | --- | --- | --- |
| 1JZ5 | protein only | 20 | 0% | 0% | 0% | 0% |
| 1JZ5 | observed Mg only | 20 | 0% | 10% | 10% | 10% |
| 1JZ7 | protein only | 20 | 0% | 85% | 90% | 20% |
| 1JZ7 | observed Mg only | 20 | 0% | 85% | 85% | 20% |

Each row comprises 20 site–seed units. Recovery is fixed-frame whole-ligand RMSD ≤ 2 Å.
Any-mode recovery is the sampling ceiling; the geometry gate and RMSD recovery are distinct criteria.

Source: archived Phase-3G PDB summary; original values reproduced as percentages.

#### Table S7. Native geometry in the two internal calibration structures

| PDB | Active site | Glu537–C1 (Å) | Glu461–O1 (Å) | O–C1–O1 (°) | All 3 criteria |
| --- | --- | --- | --- | --- | --- |
| 1JZ5 | 1JZ5_A | 2.926 | 2.452 | 99.481 | Pass |
| 1JZ5 | 1JZ5_B | 2.855 | 2.420 | 107.804 | Pass |
| 1JZ5 | 1JZ5_C | 2.794 | 2.470 | 103.257 | Pass |
| 1JZ5 | 1JZ5_D | 2.763 | 2.486 | 102.129 | Pass |
| 1JZ7 | 1JZ7_A | 3.052 | 2.526 | 123.254 | Pass |
| 1JZ7 | 1JZ7_B | 3.045 | 2.574 | 124.692 | Pass |
| 1JZ7 | 1JZ7_C | 3.029 | 2.612 | 120.800 | Pass |
| 1JZ7 | 1JZ7_D | 2.989 | 2.563 | 120.240 | Pass |

Source: archived Phase-3G native gate audit. Values rounded to three decimals for display.
